# Anticipating change: feedforward and feedback neuromolecular responses to predictable environmental fluctuations

**DOI:** 10.64898/2026.12.02.770778

**Authors:** Ranucci Maddalena, Schunter Celia

## Abstract

Environmental fluctuations shape organismal responses through reactive (feedback) mechanisms following exposure, or anticipatory (feedforward) regulation prior to exposure. As global change alters natural environmental rhythms, understanding the interplay between these mechanisms is essential for predicting ecological outcomes. Here, we investigated this dichotomy in the cleaner wrasse (*Labroides dimidiatus)*, a key species for reef health, under diel CO₂ fluctuations. Using an interrupted fluctuation regime, in which the daily CO₂ cycle ceased two days before sampling, and transcriptomic sequencing of the forebrain and hindbrain, we tracked anticipatory and ongoing neuromolecular responses across the daily cycle (9am, peak CO_2_ at 2pm, and 6pm). While CO₂ fluctuations had a limited effect on cleaner-client interaction behaviours, molecular responses showed distinct temporal and brain-region-specific patterns. Anticipatory responses involved coordinated neural, structural, and metabolic regulation, whereas responses during and following elevated CO₂ exposure were characterised by changes in cellular maintenance and neural regulation. Notably, transcriptional differences persisted after two days without the expected CO₂ peak, with pre-exposure changes in neural and metabolic pathways and feedback responses involving neuronal signalling and cellular regulation. Ultimately, we demonstrate that predictable environmental fluctuations shape underlying molecular landscapes, with implications for organisms experiencing increasingly disrupted natural environmental rhythms under global change.

## Introduction

Environmental conditions are inherently variable, requiring organisms to continuously adjust their physiology and behaviour to maintain performance and cope with change (1). Such variability can affect multiple levels of biological organisation, including physiological, behavioural and neural processes, eliciting adjustments that can be broadly regulated through feedback and feedforward mechanisms (2,3). Feedback mechanisms are reactive and promote adjustment during or after an environmental perturbation, whereas feedforward mechanisms are anticipatory and enable organisms to modify physiological, neural, and behavioural states in advance of predictable fluctuations (2,4). Although feedback regulation can be adaptive, its effectiveness depends on whether adjustments occur rapidly enough relative to the timing and magnitude of the perturbation (4). Feedforward mechanisms are especially relevant under predictable environmental regimes, where prior experience can enhance performance by enabling organisms to prepare for recurring changes (5,6). However, anthropogenic change can alter both the magnitude and temporal predictability of environmental variation, potentially affecting an organism’s ability to anticipate recurring conditions (1).

At the molecular level, both feedback and feedforward regulation can involve coordinated changes in gene expression, cellular state, and physiological function, but they differ in the timing of these changes relative to the environmental stimulus (1,2). Reactive responses are initiated following a perturbation and can activate molecular pathways that restore or maintain cellular homeostasis, in *Escherichia coli* for example, heat shock activates a chaperone-mediated response that promotes protein folding and contributes to the restoration of cellular homeostasis through a negative-feedback loop (7). In contrast, repeated or predictable environmental exposure can modify the molecular state of an organism and alter its response to subsequent conditions (8). At the organismal level, predictable environmental cycles can similarly shape anticipatory behaviour, as illustrated by diel vertical migration in zooplankton, which is timed to reduce exposure to visually hunting predators during daylight hours (1,9). Internally, circadian clocks provide a well-characterised example in animals, in which core clock regulators generate rhythmic transcriptional programmes to coordinate physiological processes across the daily cycle (10). At longer timescales, seasonal environmental cues can similarly generate epigenetic and transcriptional memory to regulate gene expression before favourable conditions return (11,12). Thus, predictable environmental fluctuations may elicit not only reactive responses during or after exposure, but also molecular and physiological changes that occur in anticipation of the expected environmental transition.

This is especially relevant in marine coastal and coral reef environments, where CO_2_ varies naturally over the course of the day and organisms experience predictable diel fluctuations driven by daily cycles of photosynthesis and respiration (13–15). However, most studies investigating the effects of elevated CO₂ on marine organisms have focused on stable elevated CO₂ conditions (16,17). Under these stable conditions, fish can exhibit changes in physiology, behaviour, and neural function (16,18–21), including learning (22), lateralisation (23), sensory orientation (24), predator-cue detection (25) and cognitive performance and cleaning behaviour (26–28). Because these responses and associated molecular changes are generally assessed during or after CO_2_ exposure, they provide limited insight into whether molecular responses can occur before a predictable CO_2_ fluctuation (2,16,29). By contrast, studies using fluctuating CO₂ regimes suggest that environmental variability can alter the outcome of CO₂ exposure. Diel CO₂ fluctuations have been shown to reduce or modify behavioural and physiological effects compared with stable elevated CO₂ exposure, indicating that prior exposure and temporal variability can influence how fishes respond to elevated CO₂ (30–32).

Elevated CO_2_ has been associated with alterations in acid-base regulation and neurotransmitter function, including GABAergic signalling, which can affect neural and behavioural processes in fish (18,19). Transcriptomic studies have also shown that elevated CO_2_ can alter pathways related to neural signalling and cellular regulation in fish brains (29). Importantly, transcriptomic responses to fluctuating CO₂ can differ from those observed under stable elevated CO₂, including changes in genes associated with circadian and temporal regulation (28,33,34). More recently, fluctuating CO₂ conditions have also been associated with altered temporal patterns of circadian alternative splicing in a coral reef fish (35). These findings suggest that predictable CO₂ fluctuations may alter not only the magnitude of responses to elevated CO₂, but also their timing and molecular organisation. However, whether repeated exposure to predictable CO₂ cycles promotes reactive regulation during exposure, anticipatory regulation before expected exposure, or a combination of both, remains unresolved.

Here, we used the bluestreak cleaner wrasse, *Labroides dimidiatus*, a key coral reef species important for the health of other fish (36), as previous studies have revealed altered cleaning behaviour and neurobiological responses in elevated CO₂, including changes in neurotransmitter systems and brain gene expression (26–28). These established behavioural and molecular responses make *L. dimidiatus* a suitable system for using CO₂ as a recurring environmental stimulus, to investigate the temporal organisation of molecular responses. Rather than aiming to reproduce the precise temporal dynamics of natural reef CO₂ fluctuations, we entrained the fish by using a controlled and predictable daily CO₂ cycle as a recurring environmental stimulus. We sampled the forebrain and hindbrain before, during and after the daily CO_2_ peak to assess whether transcriptional changes were consistent with feedforward, feedback, or mixed regulatory responses. Because the CO₂ fluctuation was repeated and predictable, we hypothesise that this exposure promotes an anticipatory component of the molecular response. Specifically, we expect transcriptional changes before the daily CO₂ increase involving pathways associated with neural function, including synaptic transmission, neural excitability, and glutamatergic and GABAergic signalling (27,34). We also expect reactive transcriptional responses during or after the expected CO₂ exposure, involving pathways associated with ion regulation, cellular homeostasis, stress and recovery from the environmental perturbation. By integrating temporal sampling, differential expression and co-expression analyses, this study tests how predictable environmental fluctuations and the sudden interruption of those fluctuations shape the temporal organisation of molecular responses in the fish brain.

## Materials and Methods

### (a) Diel CO_2_ fluctuations Experiment

To investigate how cleaner wrasse respond to predictable recurring environmental changes, we used diel CO_2_ fluctuations as a controlled environmental stimulus. The experiment consisted of three treatments designed to distinguish responses associated with repeated exposure to a predictable daily CO_2_ cycle from those persisting after the expected fluctuation was interrupted. A standardised daily CO₂ cycle was used to provide a temporally consistent environmental cue across experimental treatments (Figure 1). CO₂ was selected because previous studies in cleaner wrasse have demonstrated neural and molecular responses to elevated CO₂, providing a well-characterised environmental stimulus with which to examine the temporal organisation of biological responses.

**Figure 1.**
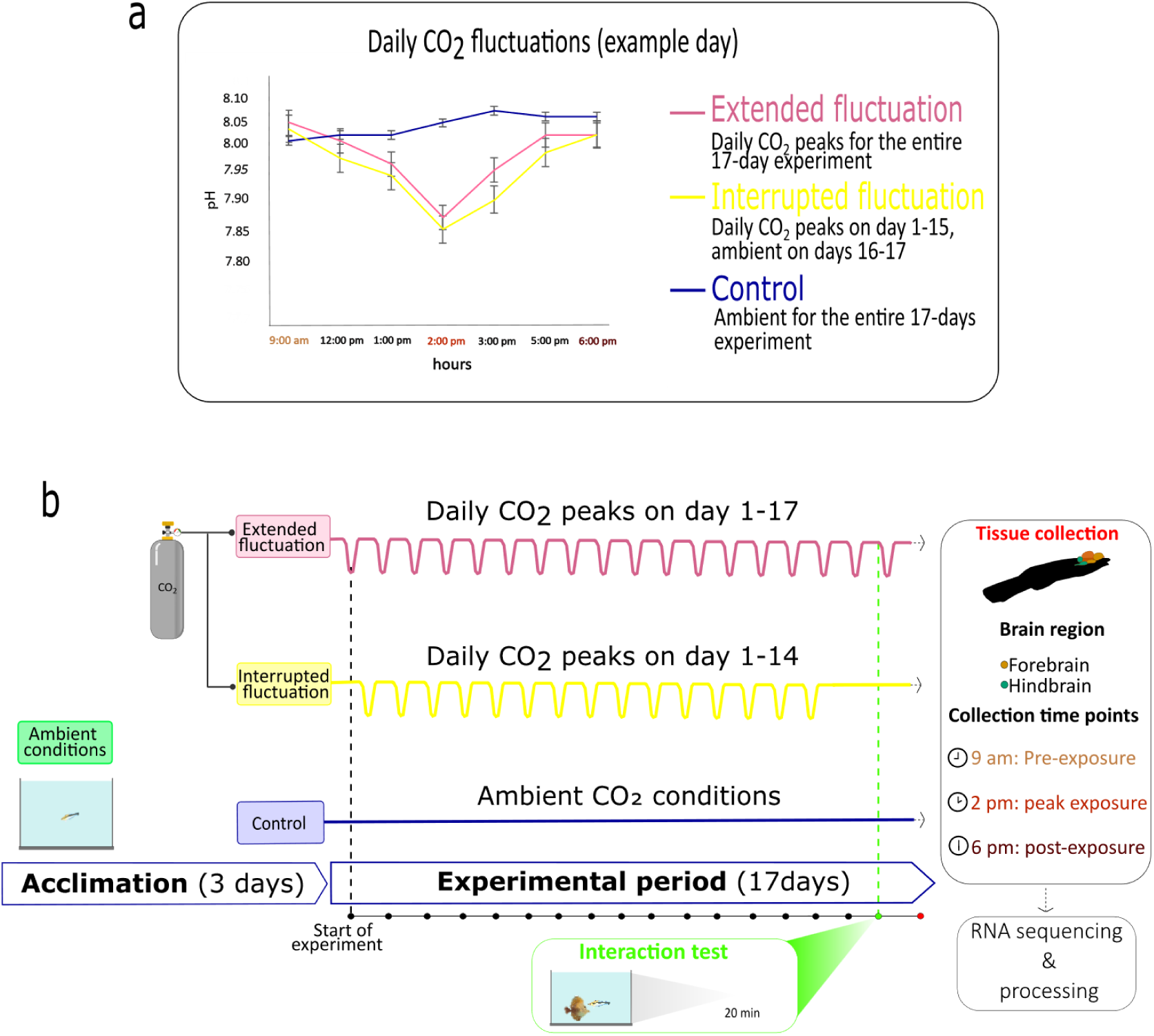
Experimental design. Fish were assigned to one of three treatments: Control, Extended fluctuation or Interrupted fluctuation. (a) daily pH profiles under the three experimental treatments, illustrating the diel CO₂ fluctuation and the timing of the daily peak. (b) Schematic representation of the experimental timeline, including acclimation, CO₂ treatments, behavioural testing and brain tissue collection. Fish in the Extended fluctuation experienced daily CO₂ peaks throughout the experimental period, whereas fish in the Interrupted fluctuation experienced the same daily CO₂ peaks for 14 days, followed by ambient CO₂ conditions from day 15 onwards. Behavioural trials were conducted on day 16. Brain tissues were collected on day 17 at 9 am, 2 pm and 6 pm to capture transcriptional responses before, during and after the expected daily CO₂ peak.

Fish were exposed for 17 days to one of three CO₂ treatments: (i) Extended fluctuation, in which CO₂ was injected daily from 10.00 to 15.30 h, producing an increase in CO₂ towards approximately 1000 µatm for 17 consecutive days; (ii) Interrupted fluctuation, consisting of the same daily CO₂ regime for 14 days followed by ambient conditions until sampling on day 17; or (iii) Control, maintained continuously under ambient CO₂ conditions (Figure 1a-b).

Adult female cleaner wrasse (*L. dimidiatus*; n = 71; total length 62.6 ± 7.1 mm; Table S1) were collected from Kenya by a local supplier (SeaLife) and transported to the Swire Institute of Marine Science (SWIMS), Hong Kong. Only females were used to minimise variation in body size and reproductive status associated with protogynous sex change. Each fish was housed individually in a 12 L tank and acclimated for three days to laboratory conditions (24.8 ± 0.11 °C, pH 8.01 ± 0.01, pCO_2_∼ 400 µatm) before the start of the experiment.

The diel CO₂ treatment was designed to reach approximately 1000 µatm pCO₂ during the elevated phase, whereas ambient conditions were maintained at approximately 400 µatm. Actual seawater carbonate chemistry varied across phases of the diel cycle, and mean pH, pCO₂, salinity and temperature measurements are reported in Supplementary Table S2. Elevated CO₂ conditions were generated by direct injection of certified CO₂ gas into each experimental rack using a controller connected to gas cylinders and regulated through a solenoid valve.

Behavioural analyses were conducted on all the individuals (Control: n = 23; Extended fluctuation: *n* = 24; Interrupted fluctuation: *n* = 24; Table S3). For transcriptomic analyses, a balanced subset of 63 individuals was selected (seven fish per treatment × time point combination; 3 treatments × 3 time points × 7 fish = 63 individuals; Table S1 and S3).

Each treatment was maintained in a separate flow-through experimental system. Natural seawater was pumped daily into a storage tank, UV-sterilised and gravity-fed into a mixing tank supplying the individual 12 L experimental tanks. CO₂ was injected into both the supply and experimental tanks from 10.00 to 15.30 h, after which pCO₂ gradually returned to ambient levels. To ensure stable water chemistry, a daily water change with NSW was performed. Temperature was regulated using a coil system linked to a sensor and a centralised computer. Manual daily measurements were conducted for temperature, salinity, and pH. Carbonate chemistry was assessed twice weekly using spectrophotometric measurements of total alkalinity at 595 nm together with pH measurements. Bicarbonate and pCO₂ were calculated using CO2SYS software. Forebrain (telencephalon and diencephalon) and hindbrain (cerebellum and brainstem) tissues were sampled on day 17 at three time points corresponding to different phases of the diel CO₂ cycle: pre-exposure (9 am), peak exposure (2 pm), and post-exposure (6 pm). Fish were euthanised by severing the spinal cord and samples were preserved in RNAlater, stored at –80 °C, and transported on dry ice to the University of Hong Kong for transcriptomic analysis.

### (b) Behavioural experiment and statistical analysis

On day 16, an interaction test was conducted to assess the effects of predictable diel CO₂ fluctuations on cleaner fish behaviour (Figure 1). Behavioural trials were conducted at 9 am, before the onset of the daily CO₂ increase in the Extended fluctuation treatment. Fish in the Interrupted fluctuation treatment had received their final diel CO₂ exposure on day 14 and had subsequently been maintained under ambient CO₂ conditions. Each cleaner fish was paired with a common client species, *Zebrasoma scopas*, previously acclimated to laboratory conditions, in a 72 L experimental tank. During a 20-minute acclimation period, the two fish were separated by a transparent partition to minimise stress. Following acclimation, interactions were recorded for 20 minutes using a front-facing camera (GoPro HERO11 Black). Between trials, water was changed to prevent contamination by chemical cues, and tanks were surrounded by blackout curtains to minimise disturbance. Videos were analysed using BORIS software (37) to quantify: (i) motivation to interact and (ii) interaction quality. To characterise motivation to interact, we measured (a) the number of interactions per trial and (b) the proportion of interactions initiated by the cleaner, calculated as the number of cleaner-initiated interactions relative to the total number of cleaner- and client-initiated interactions. To characterise interaction quality, we measured (c) total interaction duration per trial, (d) client jolts, (e) tactile stimulation events and (f) dancing events. Event-based behaviours were analysed as rates standardised per 100 s of interaction time to account for variation in total interaction duration among trials. Client jolts were used as a proxy for reduced interaction quality.

All analyses were performed in R (version 4.4.3) using the packages MASS, emmeans, broom and ggplot2. Behavioural variables were analysed at the trial level (20 min observation period). Behavioural trials were conducted after the Extended and Interrupted fluctuation treatments had diverged in recent CO₂ exposure. Treatment was therefore analysed as a categorical fixed factor with three levels: Control, Extended fluctuation and Interrupted fluctuation. Motivation to interact was characterised using the total number of interactions and the proportion of interactions initiated by the cleaner. Interaction quality was characterised using total interaction duration, client jolts, tactile stimulation events and dancing events. The proportion of cleaner-initiated interactions was calculated as the number of interactions initiated by the cleaner divided by the total number of interactions initiated by cleaners and clients. Proportions were analysed only for trials in which at least one interaction was initiated. The total number of interactions was analysed using a negative binomial generalised linear model with a log-link function. The proportion of interactions initiated by the cleaner was analysed using a quasibinomial generalised linear model fitted to the numbers of cleaner- and client-initiated interactions, because overdispersion was detected in the initial binomial model. Total interaction duration was analysed using a Gaussian linear model. Counts of client jolts, tactile stimulation events and dancing events were analysed using negative binomial generalised linear models with the logarithm of total interaction duration divided by 100 included as an offset, thereby estimating event rates per 100 s of interaction time. Event-rate models were fitted only for trials with positive interaction duration. Overall treatment effects were evaluated using likelihood-ratio tests for negative binomial models and F-tests for the Gaussian and quasibinomial models. When overall treatment effects were significant, pairwise comparisons among treatments were performed using estimated marginal means with Tukey adjustment. Model fit was assessed by visually inspecting Pearson residuals plotted against fitted values and by checking for influential observations (Figure S1; Table S4). For the Gaussian model, residual normality and homoscedasticity were additionally assessed using a residual quantile–quantile plot and a plot of residuals against fitted values. Estimated treatment means and their standard errors were obtained on the response scale. Statistical significance was set at α = 0.05.

### (c) RNA sequencing and processing

Total RNA was extracted from forebrain and hindbrain tissues using the RNeasy Mini Kit (Qiagen), following the manufacturer’s instructions. RNA quality was assessed prior to library preparation, and only samples with an RNA integrity number (RIN) > 6.4 were retained for sequencing. Libraries were sequenced as 150 bp paired-end reads on an Illumina NovaSeq 6000 platform at the Centre for PanorOmic Sciences (CPOS), The University of Hong Kong. Raw read quality was assessed using FastQC (v0.11.9). Adapter sequences and low-quality bases were removed using Trimmomatic (v0.39) (38) with the following parameters: “ILLUMINACLIP:AdaptorsCPOS.fa:2:30:10 SLIDINGWINDOW:4:20 MINLEN:40”. Trimmed reads (on average 35.31 ± 1.92 million read pairs per forebrain library and 39.32 ± 2.43 million read pairs per hindbrain; Supplementary Table S5) were aligned to the *Labroides dimidiatus* reference genome using HISAT2 (v2.2.0) (39). Mapping resulted in an average alignment rate of 92.46 ± 0.51% for forebrain and 90.24 ± 0.74% for hindbrain libraries, with 26.35 ± 2.14 million and 30.97 ± 1.98 million read pairs aligning concordantly exactly once, respectively (Table S5). Gene-level counts were subsequently generated using featureCounts (v2.1.1) (40).

### (d) Classification of feedforward and feedback transcriptional responses

DEGs and WGCNA modules were classified as feedforward- or feedback-associated responses according to the treatment and sampling time point in which they were detected. Feedforward-related responses were defined as transcriptional patterns detected before the expected daily CO₂ peak under Extended fluctuation at pre-exposure (9 am) or before the corresponding expected increase in the Interrupted fluctuation treatment. The Interrupted fluctuation treatment was designed to test whether transcriptional states associated with repeated predictable CO_2_ cycles persisted after the daily CO_2_ peak had ceased. Fish in the Interrupted fluctuation treatment had previously experienced repeated daily CO₂ cycles but were maintained under ambient conditions for two consecutive days before sampling. Responses detected under Interrupted fluctuation at 2 pm and 6 pm were therefore considered exposure-history-associated responses, rather than direct feedback responses to elevated CO₂. These responses could reflect persistent effects of previous exposure, continued temporal regulation associated with the previously experienced CO₂ cycles, or adjustment to their absence. Feedback-related responses were defined as transcriptional patterns detected under Extended fluctuation during peak exposure (2 pm) or post-exposure (6 pm), when responses could reflect immediate or recent exposure to elevated CO₂. This classification was applied to both differential expression and co-expression analyses. Modules significantly associated with Control were not classified as treatment-specific feedforward or feedback responses and were considered separately as potential baseline temporal patterns.

### (e) Gene expression analyses

Differential expression analyses were performed in R (v4.4.3) using the DESeq2 package (v1.38) (41). Library size differences were accounted for using the default median-of-ratios normalisation implemented in DESeq2. A body condition index was calculated for each individual and tested for differences among treatments and sampling time points using a two-way ANOVA. Body condition did not differ significantly among treatments (F₂,₅₄ = 1.98, p = 0.148), sampling time points (F₂,₅₄ = 0.49, p = 0.617), or their interaction (F₄,₅₄ = 0.10, p = 0.981; Table S6; Figure S2). Therefore, body condition was not included as an additional covariate in the differential expression models. Differential expression was analysed separately for forebrain and hindbrain and independently at each sampling time point: pre-exposure, peak exposure and post-exposure. Within each time point, treatment was included as the explanatory factor in the model (*design = ∼ treatment*), with Control, Extended fluctuation and Interrupted fluctuation analysed as separate levels. Wald tests were used to evaluate pairwise contrasts between treatments (Control vs Extended exposure, Control vs Interrupted fluctuation and Extended vs Interrupted). Potential outliers were identified by principal component analysis (PCA) and excluded prior to downstream analyses (Figures S3 and S5). Genes were considered differentially expressed when the Benjamini–Hochberg-adjusted P-value was below 0.05 and the absolute log₂ fold change exceeded 0.3.

### (f) Weighted Gene Co-expression Network Analysis

To identify modules of co-expressed genes associated with responses to daily CO₂ fluctuations, Weighted Gene Co-expression Network Analysis (WGCNA; v1.72-5) was performed separately for forebrain and hindbrain. Variance-stabilised expression values generated using DESeq2 were used as input for network construction. Pairwise correlations between genes were calculated using Pearson correlation, and soft-thresholding powers of β = 4 (forebrain) and β = 6 (hindbrain) were selected to approximate scale-free topology (Figures S7a-b and S9a-b). Signed adjacency matrices were then constructed. Adjacency matrices were transformed into topological overlap matrices (TOM), and modules were defined by hierarchical clustering using the dynamic tree cut algorithm (minModuleSize = 30; Figure S7c; Figure S9c). Modules with highly correlated eigengenes were merged at a cut height of 0.25. Module eigengenes (first principal component of each module) were correlated with treatments and sampling time points using Pearson correlation. Categorical variables were binarised prior to analysis, and significance was assessed using Student’s t-tests. Associations were visualised as correlation heatmaps (Figure S8 and S10). Modules significantly associated with treatments or sampling time points were subjected to Gene Ontology (GO) enrichment analysis using the clusterProfiler package in R (42) with species-specific annotations. Enrichment was tested against all expressed genes as background, and p-values were adjusted using the Benjamini–Hochberg method. GO terms with FDR < 0.05 were considered significantly enriched. For visualisation, up to three significant, non-redundant GO terms were selected for each module and displayed as dot plots; summaries of GO categories were displayed as bar plots.

## Results

### (a) Behavioural results

Behavioural responses were assessed at 9 am, before the CO_2_ increase in the Extended fluctuation treatment and the corresponding expected increase in the Interrupted fluctuation treatment. Treatment had limited effects on cleaner–client interactions, with the exception of the proportion of interactions initiated by cleaners. The total number of interactions did not differ significantly among treatments (LRT = 1.63, P = 0.444; Figure 2a), and total interaction duration was also not significantly affected by treatment (F = 0.96, P = 0.386; Figure 2c). Treatment affected the proportion of interactions initiated by cleaners (F = 3.45, P = 0.038; Figure 2b), with model-based estimates lower under Interrupted fluctuation than under Control and Extended fluctuation. However, Tukey-adjusted pairwise comparisons did not reach statistical significance. Client jolt rates did not differ significantly among treatments (LRT = 4.14, P = 0.126; Figure 2d), similar to tactile stimulation and dancing rates (tactile stimulation: LRT = 4.59, P = 0.101; dancing: LRT = 3.63, P = 0.163; Figure 2e,f).

**Figure 2.**
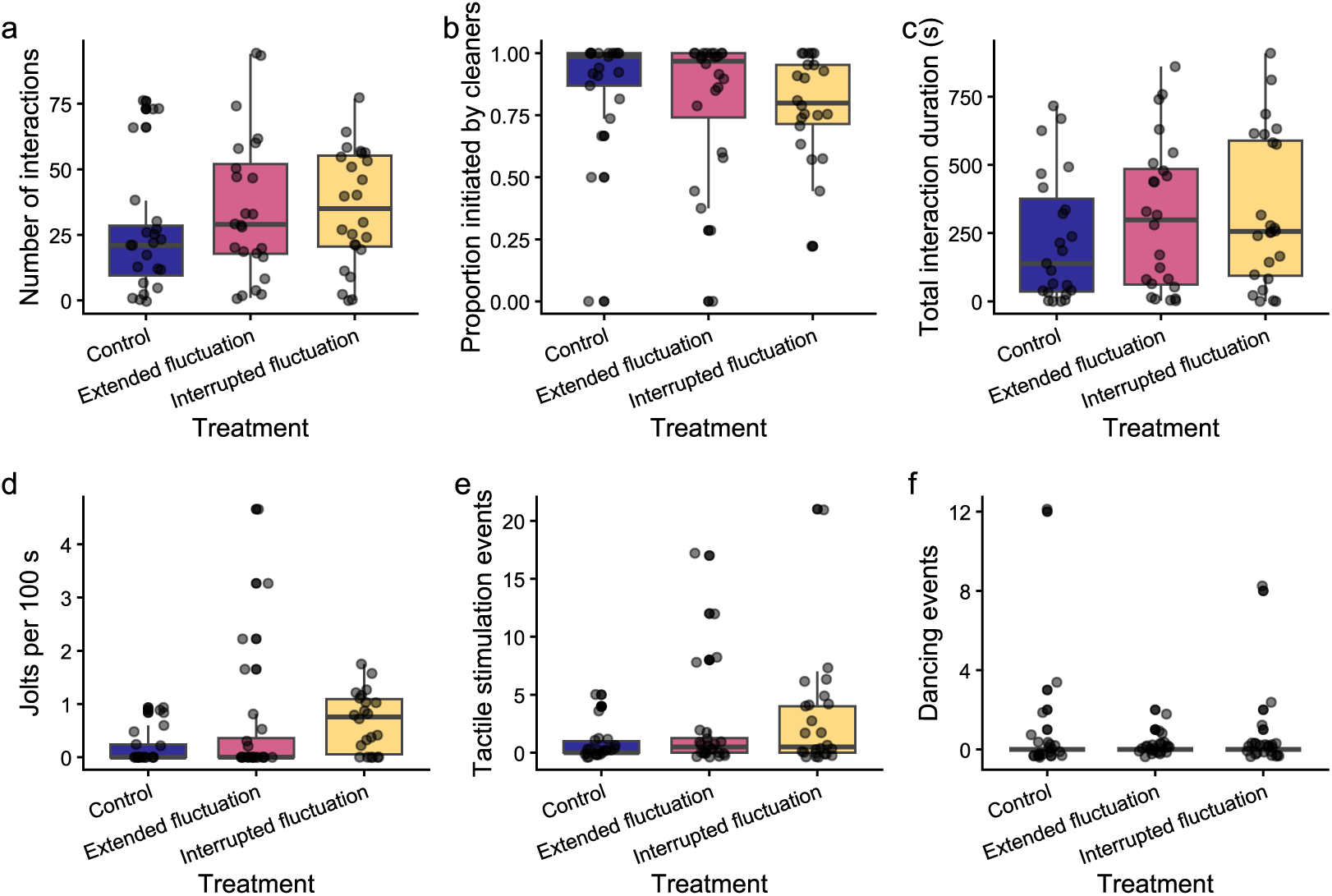
Behavioural responses during interaction trials across Control, Extended fluctuation and Interrupted fluctuation treatments. (a) Number of interactions, (b) proportion of interactions initiated by cleaners, (c) total interaction duration, (d) client jolts per 100 s of interaction time, (e) tactile stimulation events per 100 s of interaction time and (f) dancing events per 100 s of interaction time. Boxes represent the median and interquartile range, and points represent individual trials.

### (b) Feedforward responses

At 9 am, before the daily CO_2_ increase in the Extended fluctuation treatment or the corresponding expected increase in the Interrupted fluctuation treatment, transcriptional responses were detected in both brain regions, although their extent and associated biological processes differed between forebrain and hindbrain. In the forebrain, few DEGs were detected at 9 am, with four DEGs detected under Extended fluctuation and six under Interrupted fluctuation (Table S7). Under Extended fluctuation, the DEGs included *entpd2*, involved in extracellular nucleotide signalling, whereas under Interrupted fluctuation they included *pla2g4c*, involved in membrane phospholipid metabolism and lipid signalling. However, network analysis revealed coordinated module-level expression patterns that were not captured by differential expression alone. Under Extended fluctuation, these associations were primarily related to neuronal connectivity, synaptic plasticity and neural support processes. One module was negatively correlated with Extended fluctuation at 9 am (MEcyan, R = −0.30, P = 0.02; Figure 3a; Figure S8-9), with genes involved in neuronal connectivity and synaptic organisation including axon guidance and glutamate receptor signalling (Tables S8-9). A second module showed a similar negative association (MEwhite, *R*=−0.34, *P*=0.007; Figure 3a; Figure S8). Although this module showed no significant enrichment, it contained several genes involved in neuronal signalling and structural plasticity, including *shisa9*, associated with glutamate receptor regulation, as well as *gap43, cdc42, abi1* and *mapt*, which are involved in neurite growth, actin remodelling, dendritic structure and microtubule stability, respectively (Table S9). Together, these modules were consistent with coordinated modulation of neuronal connectivity and synaptic plasticity before the daily CO₂ peak.

**Figure 3.**
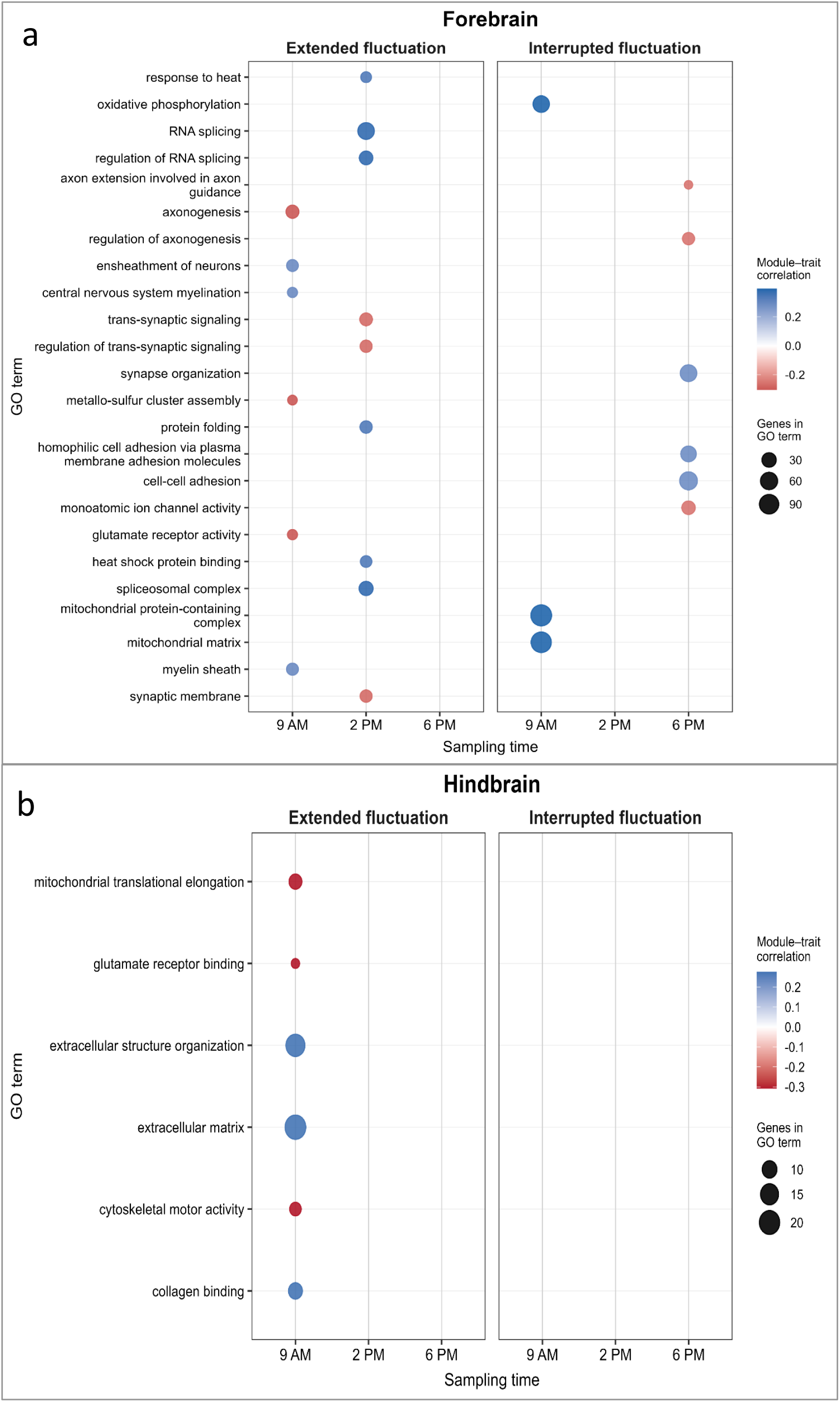
Functional enrichment of co-expression modules associated with diel CO₂ treatments across sampling times in (a) forebrain and (b) hindbrain. Selected significantly enriched Gene Ontology (GO) terms are shown for co-expression modules associated with specific treatment × sampling-time combinations. Up to three significant, non-redundant GO terms were retained per module. Feedforward responses were assessed at 9 am, before the expected CO₂ increase in the Extended and Interrupted fluctuation treatments; feedback responses were assessed during and following Extended fluctuation, while responses following interruption of the expected exposure (Interrupted fluctuation) after 9 am were considered responses associated with exposure history. Empty treatment × time combinations indicate that no GO terms from the selected modules were found. Point colour represents the module–trait correlation coefficient (blue, positive; red, negative), and point size represents the number of genes associated with each GO term.

A second aspect of the forebrain feedforward response involved glial and axonal support. Under Extended fluctuation, a module associated with pre-exposure at 9 am was positively correlated this treatment–time-point combination (MEmidnightblue; R = 0.29; P = 0.02; Figure 3a; Figure S8) and was enriched for genes involved in myelination, axon ensheathment, oligodendrocyte differentiation and gliogenesis (Tables S8-9). The forebrain feedforward response also involved mitochondrial energy metabolism, although this response differed according to exposure history. One module was positively correlated with Interrupted fluctuation at 9 am (MEyellow, R = 0.39, P = 0.002; Figure 3a; Figure S8), showing enrichment for terms related to oxidative phosphorylation, electron transport, mitochondrial respiratory chain complex I assembly and mitochondrial translation (Tables S8-9).

In the hindbrain, feedforward responses were more evident at the DEG level than in the forebrain. Before the daily peak at 9 am, 17 DEGs were detected under Extended fluctuation and six under Interrupted fluctuation, with *mmp1* shared between the two treatments (Table S7). These genes were associated with extracellular matrix remodelling, neuronal and cytoskeletal organisation and ribosome biogenesis, including *mmp1, mical1* and *gar1*. We also found an association with Extended fluctuation during the pre-exposure phase at 9 am (MEgreenyellow, *R* = 0.28, P=0.03; Figure 3b; Figure S10), with genes related to extracellular matrix, collagen-containing extracellular matrix, basement membrane and extracellular matrix organisation (Table S7). A second module associated with mitochondrial translation and mitochondrial ribosome terms was negatively correlated with Extended fluctuation at 9 am (MEtan, R=−0.31, P=0.02; Figure 3b; Figure S10; Table S8). Thus, feedforward responses in the hindbrain were characterised by stronger DEG-level changes than in the forebrain, together with coordinated modulation of extracellular matrix and mitochondrial translation-related pathways.

### (c) Responses associated with exposure history under Interrupted fluctuation treatment

Fish in the Interrupted fluctuation were kept under ambient CO_2_ conditions for two consecutive days prior to sampling. Therefore, transcriptional responses detected at 2 pm and 6 pm were considered effects of prior exposure rather than direct feedback responses to elevated CO_2_. These patterns may reflect persistent transcriptional effects or ongoing temporal regulation despite the absence of the expected CO₂ fluctuations. In the forebrain, no DEGs were detected under Interrupted fluctuation at 2 pm, the time the daily CO_2_ peak would normally occur, whereas three DEGs were detected at 6 pm (Table S7). At 6 pm, co-expression analysis revealed networks were associated with synapse organisation, neuronal connectivity, ion channel activity and membrane excitability (Figure 3a; Table S8). Specifically, a gene module with genes involved in synapse organisation, cell–cell adhesion, axon guidance, calcium ion transport into the cytosol and glutamate receptor activity was positively correlated with Interrupted fluctuation at 6 pm (MEblue, R = 0.28, P = 0.03; Figure 3a; Figure S8; Table S8). In contrast, the salmon module was negatively correlated with Interrupted fluctuation at 6 pm (MEsalmon, R = −0.25, P = 0.05; Figure 3a; Figure S8; Table S8) with genes related to monoatomic ion channel activity, regulation of membrane potential and axon guidance. Thus, distinct neuronal signalling and excitability-related gene networks showed contrasting associations with the Interrupted fluctuation treatment at 6 pm.

In the hindbrain, no DEGs were detected under Interrupted fluctuation at 2 pm, whereas 28 DEGs were detected at 6 pm, including genes linked to extracellular matrix organisation (col6a2), stress responses (atf3), ion transport (slc39a12) and energy metabolism (*gpi*, *aldoa*, *pgam2* and *pygm*) (Table S7). No co-expression patterns were found in the hindbrain during the peak and post exposure time points (Figure S10).

### (d) Feedback responses (Extended fluctuation)

Under Extended fluctuation, transcriptional responses during and after the daily CO₂ peak were considered as feedback-associated responses. In the forebrain, five DEGs were detected during peak CO₂ exposure at 2 pm, including the sodium-phosphate symporter *slc20a2* (Table S7). At the co-expression level, the forebrain response during peak CO₂ involved coordinated changes in pathways related to RNA processing, protein homeostasis and synaptic function. Two positively associated co-expression networks were related to RNA and protein homeostasis. The first was positively correlated with Extended fluctuation at 2 pm (MEmagenta, R = 0.36, P = 0.003; Figure 3a; Figure S8) and showed enrichment for mRNA processing, RNA splicing, spliceosomal complex and mRNA binding (Table S8). A second expression network showed the same positive association (MEdarkgrey, R = 0.33, P = 0.008; Figure 3a; Figure S8) but was enriched for protein folding, heat shock protein binding, protein refolding and response to unfolded protein (Table S7). In contrast, a negatively associated expression network was enriched for trans-synaptic signalling, synaptic membrane, presynapse and synaptic vesicle cycle (MEsteelblue, R = −0.27, P = 0.03; Figure 3a; Figure S8; Table S8). Thus, the coordinated forebrain response during peak Extended exposure involved RNA processing and protein homeostasis pathways together with changes in synaptic functions. No DEGs were detected in the forebrain under Extended fluctuation at 6 pm (Table S7).

In the hindbrain, four DEGs were detected during peak CO_2_ exposure at 2 pm, including a chloride channel-like transcript and three unannotated transcripts. At 6 pm, 10 DEGs were detected under Extended fluctuation, including genes associated with ion transport (*slc39a12*), extracellular or matrix-associated processes (*habp2*) and immune/complement-related responses (*c9* and a perforin-like transcript) (Table S7). At the co-expression level, one module was positively correlated with Extended fluctuation at 6 pm (MElightcyan, R = 0.36, P = 0.005; Figure 3b; Figure S10). Although this module showed no significant functional enrichment, it contained several genes related to neural function, including *grik1* and *syt9*, associated with glutamatergic signalling and synaptic vesicle function, respectively, and *dscam* and *sema5a*, involved in neuronal connectivity and axon guidance (Table S8-9).

## Discussion

Our results demonstrate that predictable diel CO₂ fluctuations drive temporally organised transcriptional responses in the fish brain through a combination of feedforward as well as feedback regulatory mechanisms. After repeated exposure to a daily CO₂ cycle, distinct transcriptional profiles emerged prior to the expected environmental shift, consistent with the brain altering its molecular state in anticipation of the recurring stimulus. When this predictable fluctuation was interrupted, the temporal transcriptional patterns persisted despite the absence of the expected CO₂ peak. This suggests that previous exposure leaves a persistent transcriptional signature that may influence the temporal organisation of brain molecular responses, even in the absence of the immediate environmental cues.

Transcriptional changes detected prior to the expected daily CO₂ increase strongly align with feedforward regulation, wherein biological responses anticipate a predictable and recurring environmental shift (1). Previous studies in coral reef fishes have shown that elevated CO_2_ can alter the expression of circadian related genes, with diel fluctuations influencing the temporal regulation of brain molecular responses (29). Notably, these pre-exposure responses exhibited regional specificity within the brain. In the forebrain, early transcriptional changes were primarily associated with neuronal connectivity, synaptic organisation, and glial/axonal support, indicating that the forebrain undergoes transcriptional changes before the onset of the expected CO₂ peak. Such responses may reflect the broader capacity of biological systems to use the information from prior experience to anticipate recurrent environmental changes (43). Previous studies have demonstrated that synaptic organisation and neural responsiveness can be regulated by endogenous circadian mechanisms, including rhythmic changes in synaptic structure and neuronal excitability (44,45). In this context, the pre-exposure regulation of genes associated with synaptic organisation and signalling may reflect a primed neural state, potentially altering neural responsiveness before the expected CO₂ increase. Such anticipatory transcriptional responses may be shaped by repeated exposure to the predictable diel CO₂ cycle.

Crucially, the specific neural pathways exhibiting this pre-exposure regulation are well-documented targets of elevated CO₂ in teleost fishes. For instance, sustained exposure to elevated CO₂ in *L. dimidiatus* has been shown to alter pathways associated with GABAergic and glutamatergic signalling and synaptic transmission (33). Similar CO₂-induced changes in neural signalling have been reported in the central nervous systems of other fishes (20,46,47). More recently, <u>Kang et al., 2024</u> identified potential regulatory associations between long non-coding RNAs and genes involved in glutamatergic and GABAergic signalling in the brains of coral reef fish exposed to elevated CO₂. However, a critical distinction is that previous studies detected responses associated with these neural processes during prolonged elevated CO₂ exposure. In contrast, our experiment reveals that related neural pathways show transcriptional changes before the daily CO₂ increase occurs. The pre-emptive regulation of known CO₂-responsive neural processes provides transcriptional evidence consistent with an anticipatory mechanism, whereby repeated exposure to predictable environmental rhythms allows fish to modify their neural systems before encountering the physiological perturbation.

Specific genes within the pre-exposure response further suggest the potential involvement of neural plasticity in anticipatory regulation. For example, *gap43*, involved in neuronal growth and axonal plasticity, has previously been associated with neuronal projection responses under elevated CO₂ in European sea bass (49). The same pre-exposure module also contained *shisa9,* which encodes an auxiliary AMPA-receptor protein involved in the regulation of short-term synaptic plasticity (50). Interestingly, previous studies in zebrafish have demonstrated that synaptic organisation can be regulated by endogenous circadian mechanisms, including rhythmic changes in synaptic structures involving proteins associated with AMPA receptor organisation (44). Furthermore, diel CO₂ fluctuations have been shown to influence the temporal regulation of genes involved in neuronal functioning and synaptic activity in coral reef fish (35). Together, these findings suggest that neural plasticity-related processes may be subject to temporal regulation in response to recurring environmental changes. In this context, the presence of *gap43* and *shisa9* within the pre-exposure module is consistent with a potential role for neuronal plasticity-related pathways in contributing to the temporal organisation of neural responses to predictable CO₂ fluctuations.

In contrast, in the hindbrain a distinct pre-exposure transcriptional profile was observed, characterised by changes in pathways associated with extracellular matrix (ECM) organisation, cytoskeletal processes, and mitochondrial translation. The neural ECM is an active regulator of synaptic stability and plasticity (51,52). In the zebrafish hindbrain, ECM remodelling has been shown to regulate the stability of newly formed synapses and to contribute to experience-dependent synaptic plasticity (53). The pre-exposure regulation of ECM and cytoskeletal processes observed here may therefore reflect changes in the molecular regulation of neuronal structural organisation associated with the anticipatory transcriptional state. Such regulation could influence the stability and capacity for subsequent remodelling of neural circuits, potentially shaping how hindbrain networks respond once the environmental change actually occurs. Beyond these structural processes, the negative association of the mitochondrial translation-related module with Extended fluctuation at 9 am suggests that the pre-exposure transcriptional response also involved mitochondrial protein synthesis-related pathways. Previous studies have reported CO₂-induced transcriptional changes in brain metabolic pathways, including those involved in mitochondrial respiration and energy production (54). Similarly, comparative brain transcriptomic analyses of fishes inhabiting naturally elevated CO₂ environments have identified changes in energy metabolism-related pathways across multiple species (55). Such findings highlight the importance of metabolic regulation in fish exposed to elevated CO₂, while mitochondrial adjustments more broadly contribute to the maintenance of cellular energy homeostasis under changing environmental conditions (56). Such changes suggest that mitochondrial protein synthesis-related processes may also contribute to the temporal organisation of the hindbrain transcriptional response to predictable CO₂ fluctuations.

Even when the established CO₂ cycle was interrupted for two days, transcriptional differences remained detectable at 9 am, which was before the expected daily CO₂ increase would have normally occurred. This indicates that prior exposure exerts a persistent influence on the brain’s baseline transcriptional state. In the forebrain, this included a module associated with mitochondrial energy metabolism, indicating that metabolic-related transcriptional differences are still detectable before the expected CO₂ increase despite the lack of exposure. Such persistent transcriptional signatures following stressor cessation have also been reported in adult zebrafish, where gene-expression differences remained detectable after cortisol levels returned to control values (57). Interestingly, while no differentially expressed genes were detected at 2 pm (the time of the expected CO₂ peak), transcriptional differences re-emerged at 6 pm. This may represent an active readjustment due to exposure history dependent state, or a novel response to the interruption of the predictable rhythm.

During peak CO₂ exposure under Extended fluctuation, the forebrain transcriptional profile shifted towards processes indicative of reactive feedback-associated regulation. In contrast to the anticipatory pre-exposure state, enriched functions during the peak included RNA processing and protein homeostasis, concomitant with the negative association of modules governing synaptic signalling and presynaptic function. The enrichment of protein-folding, refolding and unfolded protein response (UPR) terms is consistent with the recruitment of protein quality control and cellular stress-response mechanisms during ongoing exposure. This closely mirrors the UPR- and chaperone-related responses reported in fish brains under elevated CO₂ conditions (54). The concurrent enrichment of RNA-processing and splicing pathways points to an additional post-transcriptional component of the stress response, aligning with recent evidence that elevated and fluctuating CO₂ can alter temporal splicing patterns in fish brains (35). Synaptic pathways also remained modulated during peak exposure, in line with previous evidence that high CO₂ alters neurotransmission-related pathways in *L. dimidiatus* (33).

The hindbrain showed a distinctly different temporal response from the forebrain, characterised by relatively limited transcriptional changes during peak CO₂ exposure and a more evident response after exposure at 6 pm. This temporal pattern contrasts with previous work in *L. dimidiatus* under sustained high CO₂, where the hindbrain showed the largest transcriptional response among brain regions and extensive changes in stress- and neurotransmission-related pathways (33). The divergence suggests that diel CO₂ fluctuations may engage the hindbrain through different regulatory dynamics than sustained high-CO₂ exposure. In our study, the later hindbrain response included genes associated with ion transport, extracellular-matrix processes, and immune-related functions. A module positively associated with Extended fluctuation at 6 pm also contained genes related to glutamatergic signalling, synaptic vesicle function, and neuronal connectivity, which suggests that transcriptional responses in the hindbrain may be temporally delayed, remaining relatively limited during the CO₂ peak and becoming more evident after exposure.

Despite these structured temporal transcriptional responses, behavioural effects were limited under the conditions tested. The number and total duration of cleaner–client interactions remained unchanged across treatments, although an overall treatment effect was detected for the proportion of cleaner-initiated interactions, with lower model-based estimates under Interrupted fluctuation. However, pairwise comparisons did not reach statistical significance. This limited behavioural response, despite the transcriptional changes observed in the brain, may partly reflect the nature and timing of the CO₂ exposure. While several behavioural effects of elevated CO₂ in reef fishes have been reported under sustained exposure, diel CO₂ fluctuations can mitigate the severity of behavioural abnormalities compared with stable elevated-CO₂ conditions (31). In our experiment, fish experienced elevated CO₂ for only a portion of the day, with conditions returning towards ambient levels between daily peaks. This intermittent exposure may therefore have provided a physiological recovery window, potentially limiting behavioural effects associated with repeated CO₂ exposure. Additionally, the timing of behavioural testing may also have contributed to the limited treatment effects, as trials were conducted at 9 am, before the onset of the daily CO₂ increase, and thus primarily captured carry-over effects rather than acute behavioural responses that might occur during peak elevated CO₂.

Our results demonstrate that repeated exposure to temporally structured environmental variation is associated with distinct brain transcriptional states before, during, and after a recurring CO₂ peak. Anticipatory pre-exposure responses primarily involved neural, synaptic and structural processes, whereas reactive responses during and after exposure increasingly shifted towards cellular homeostasis and other exposure-associated stress processes. The persistence and later emergence of transcriptional responses after the interruption of the daily CO₂ cycle further indicate that prior exposure history leaves a persistent molecular signature, potentially influencing the organisation of brain transcriptional responses even after the recurring environmental change no longer occurs. Ultimately, these findings highlight the importance of temporal structure and exposure history when investigating molecular responses to fluctuating environments. As global change increasingly disrupts natural environmental rhythms, understanding the interplay between these anticipatory and reactive mechanisms is essential for predicting how marine organisms cope with future environmental variability.

## Ethics

All experimental procedures were conducted in accordance with institutional and governmental guidelines for the care and use of animals in research. Ethical approval for this study was granted by the Committee on the Use of Live Animals in Teaching and Research (CULATR) of The University of Hong Kong (Protocol number: 22-051) and by the Department of Health of the Hong Kong Government (Ref. number: 24-672).

## Data availability

The RNA-Seq raw sequences are deposited in NCBI under BioProject ID PRJNA1569852.

(Reviewer link: https://dataview.ncbi.nlm.nih.gov/object/PRJNA1569852?reviewer=2fn47anvgmse2lp00l93guikag)

## Authors’ contributions

C.S.: conceptualization, funding acquisition, investigation, methodology, supervision, writing-original draft, writing-review and editing; M.R.: conceptualization, investigation, methodology, formal analysis; data curation, writing-original draft, writing-review and editing;

## Acknowledgements

We thank Hang Cheong Chan for his technical assistance and guidance in managing the experimental conditions. We also thank all members of the Schunter Lab for their valuable feedback throughout the development of this study and their contributions to discussions of the data analyses.

