## Supplementary figures for "Anticipating change: feedforward and feedback neuromolecular responses to predictable environmental fluctuations"

*Corresponding author

Correspondence: schunter@hku.hk

### BEHAVIOURAL ANALYSIS

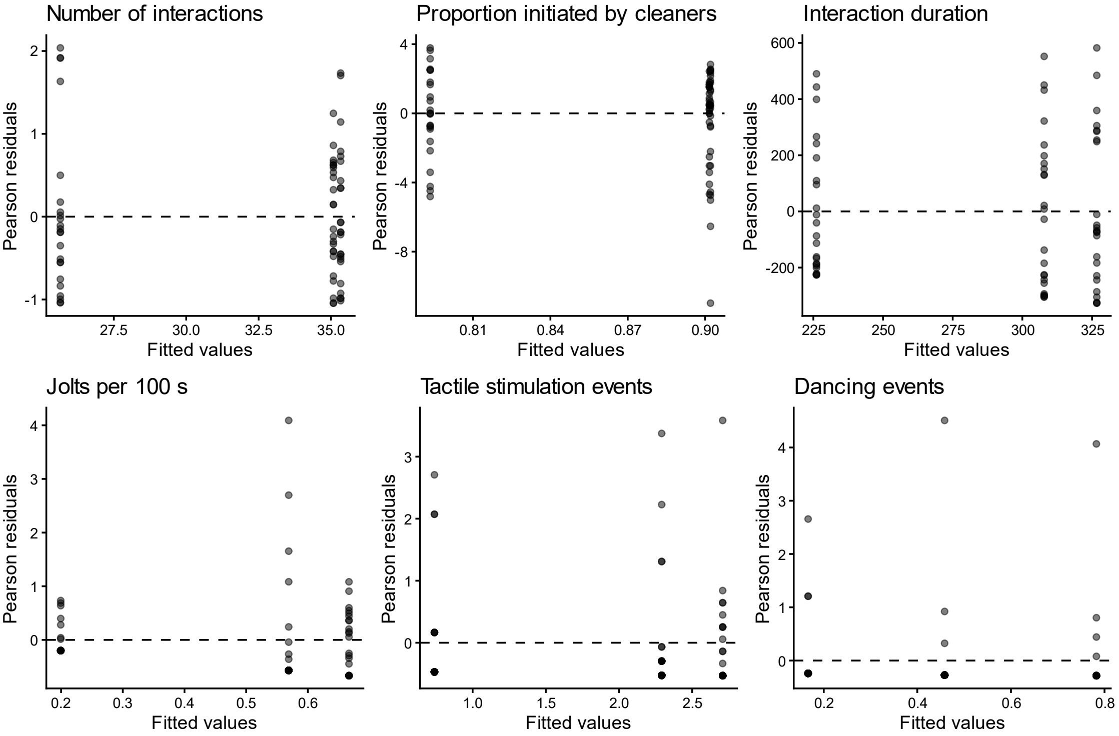


**Figure S1. Behavioural model diagnostics.** Residual diagnostics for generalized linear models (GLMs) used to assess treatment effects on behavioural responses. Pearson residuals are plotted against fitted values for models fitted to (a) number of interactions, (b) proportion of interactions initiated by cleaners, (c) total interaction duration, (d) jolts per 100 s of interaction time, (e) tactile stimulation events, and (f) dancing events.

### DIFFERENTIAL GENE EXPRESSION ANALYSIS

#### TRANSCRIPTOMIC ANALYSIS

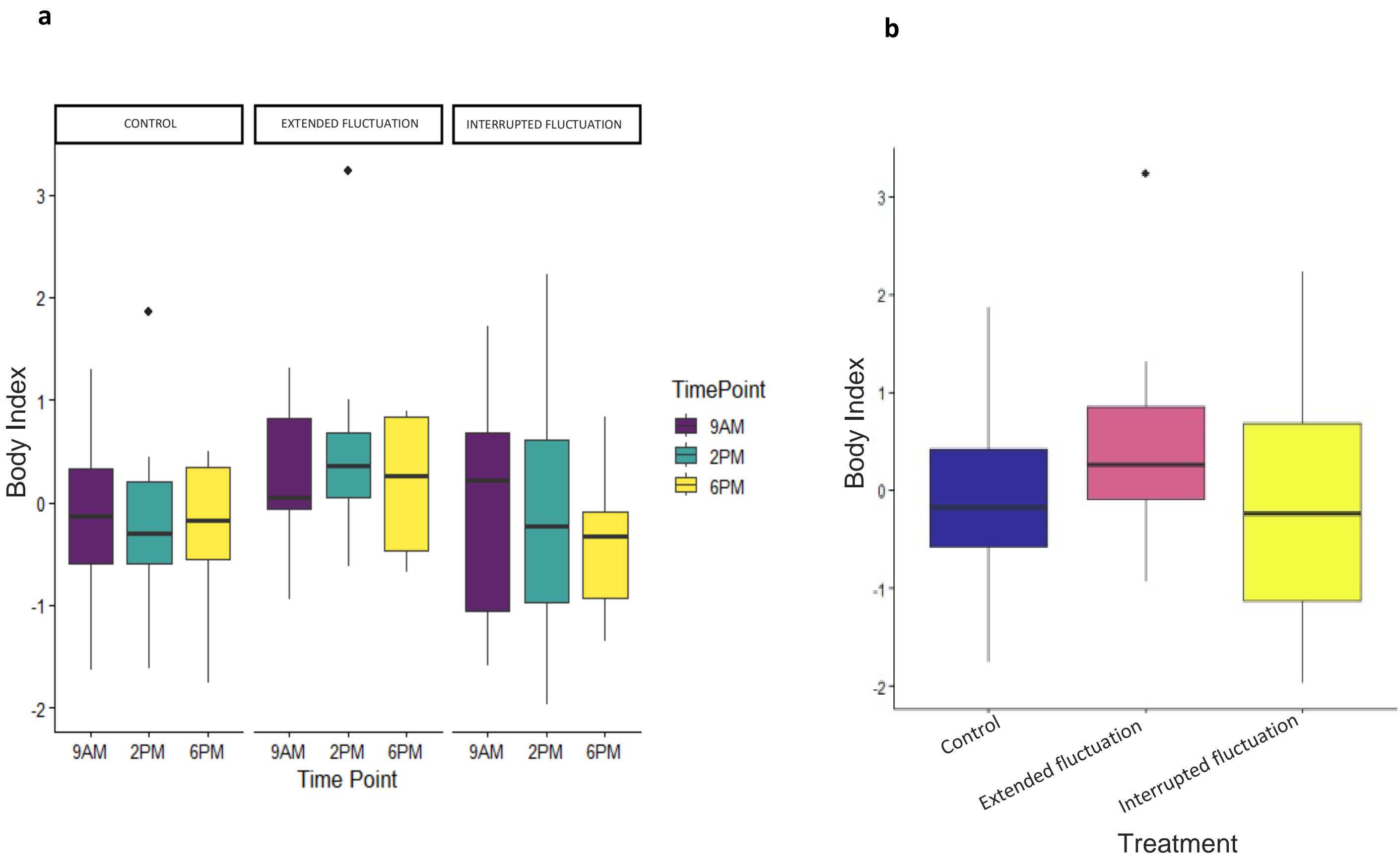



**Figure S2.** Body condition index of *Labroides dimidiatus* across $CO_2$ treatments and sampling time points. (A) Distribution of body condition index across sampling time points (9 am, 2 pm, 6 pm) for each treatment. (B) Distribution of body condition index across treatment groups (Control, $CO_2A$, $CO_2B$), pooling all time points. Boxplots show median, interquartile range, and outliers.

### FOREBRAIN TRANSCRIPTOMIC ANALYSES

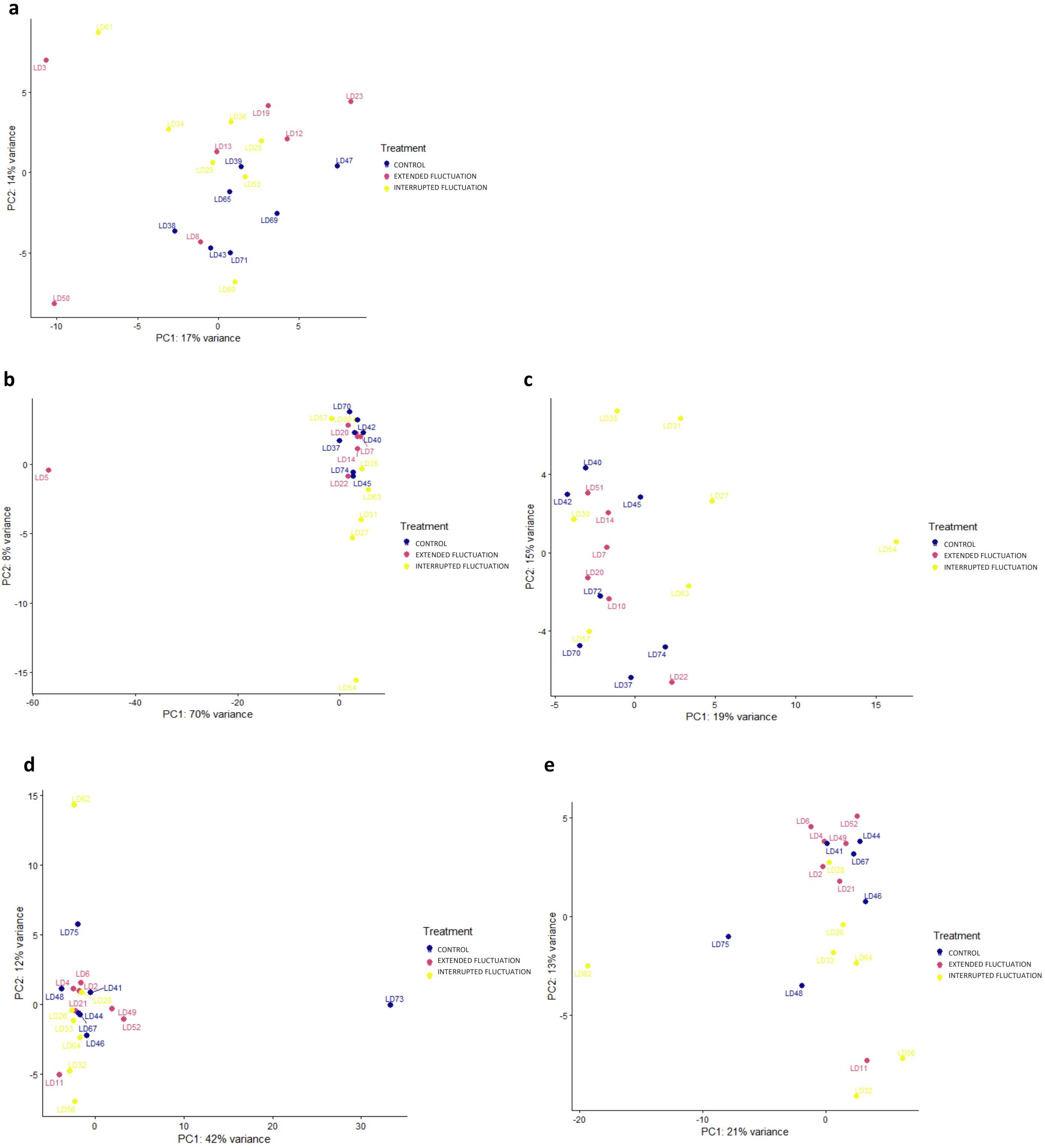



**Figure S3.** Principal component analysis (PCA) of forebrain transcriptomic profiles at pre-exposure (a), peak exposure (b-c) and post-exposure (d-e), across treatments; (b and d) PCA including all samples prior to outlier removal; (c and e) PCA after removal of samples, which was excluded from downstream analyses.

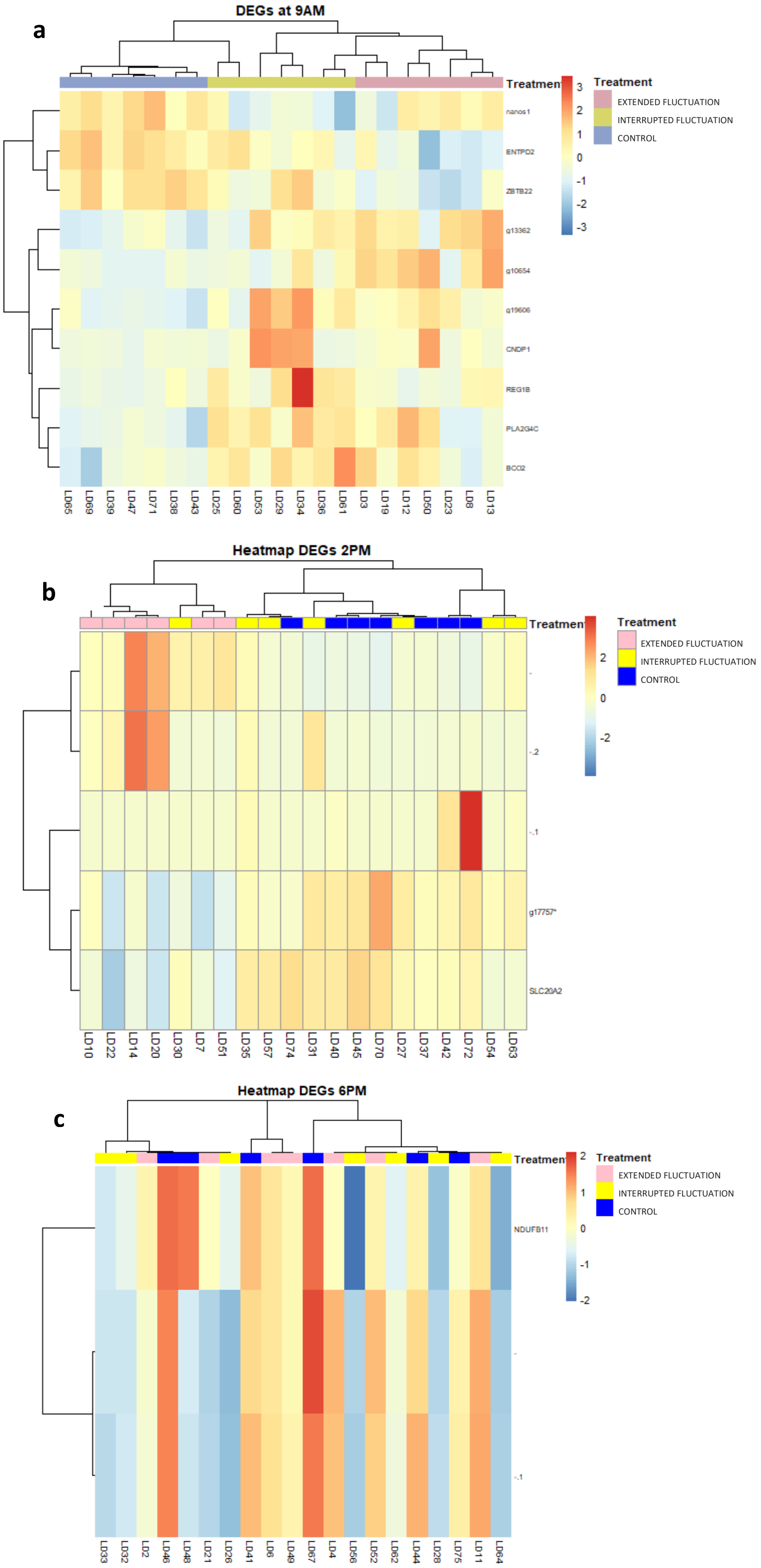

a
DEGs at 9AM
Treatment
nanos1
ENTPD2
ZBTB22
g13362
g10654
g19606
CNDP1
REG1B
PLA2G4C
BCO2
LD65 LD69 LD39 LD47 LD71 LD38 LD43 LD25 LD60 LD53 LD29 LD34 LD36 LD61 LD3 LD19 LD12 LD50 LD23 LD8 LD13
3
2
1
0
-1
-2
-3
Treatment
EXTENDED FLUCTUATION
INTERRUPTED FLUCTUATION
CONTROL
b
Heatmap DEGs 2PM
Treatment
-
-.2
-.1
g17757*
SLC20A2
LD10 LD22 LD14 LD20 LD30 LD7 LD51 LD35 LD57 LD74 LD31 LD40 LD45 LD70 LD27 LD37 LD42 LD72 LD54 LD63
2
0
-2
Treatment
EXTENDED FLUCTUATION
INTERRUPTED FLUCTUATION
CONTROL
c
Heatmap DEGs 6PM
Treatment
NDUFB11
-
-.1
LD33 LD32 LD2 LD46 LD48 LD21 LD26 LD41 LD6 LD49 LD67 LD4 LD56 LD52 LD62 LD44 LD28 LD75 LD11 LD64
2
1
0
-1
-2
Treatment
EXTENDED FLUCTUATION
INTERRUPTED FLUCTUATION
CONTROL

**Figure S4.** Heatmap of significantly differentially expressed genes (DEGs) in the forebrain pre-exposure (a), peak exposure (b) and post-exposure (c).

#### HINDBRAIN TRANSCRIPTOMIC ANALYSIS

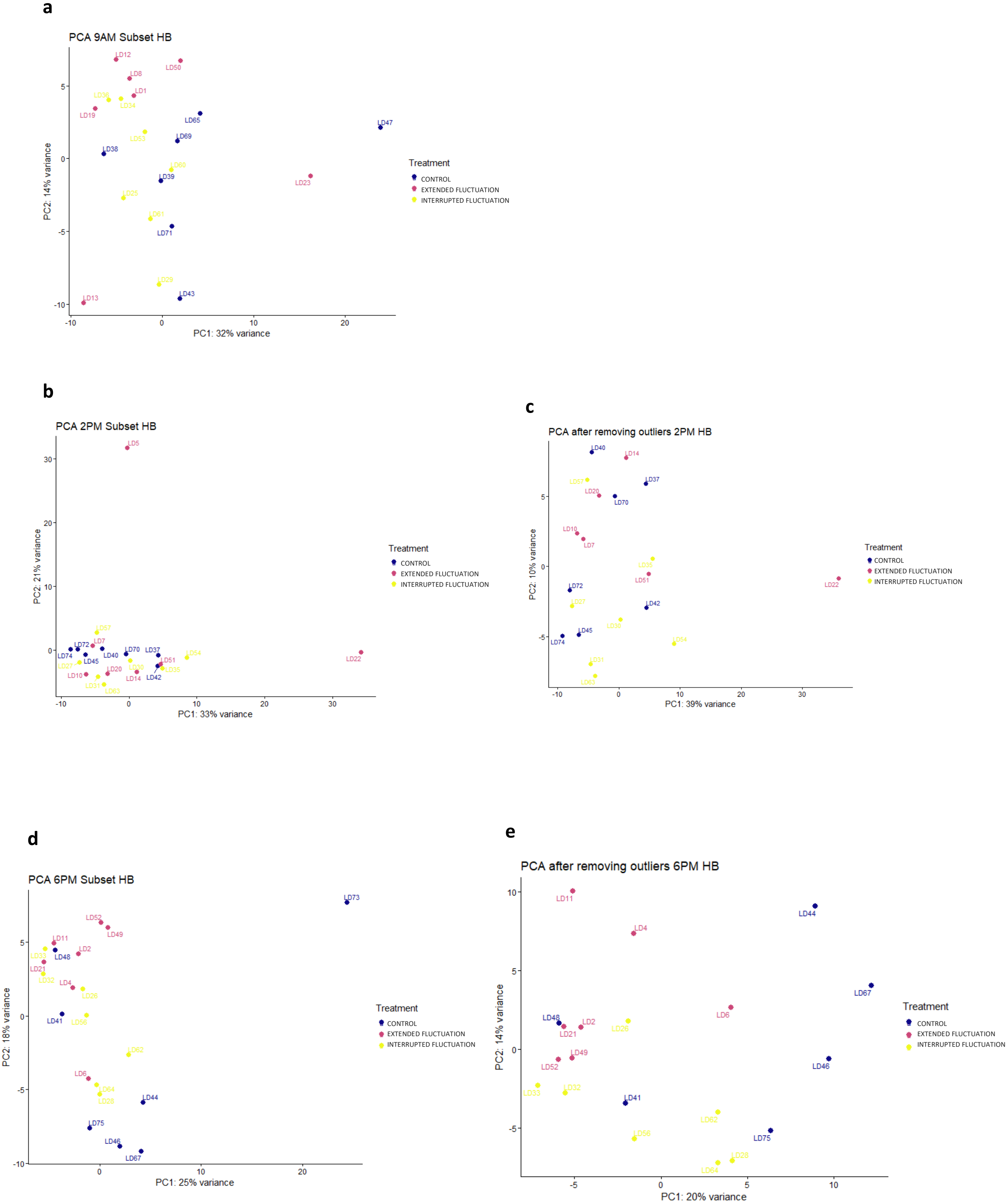

**Figure S5.** Principal component analysis (PCA) of Hindbrain transcriptomic profiles at pre-exposure (a), peak exposure (b-c) and post-exposure (d-e), across treatments; (b and d) PCA including all samples prior to outlier removal; (c and e) PCA after removal of samples, which was excluded from downstream analyses.

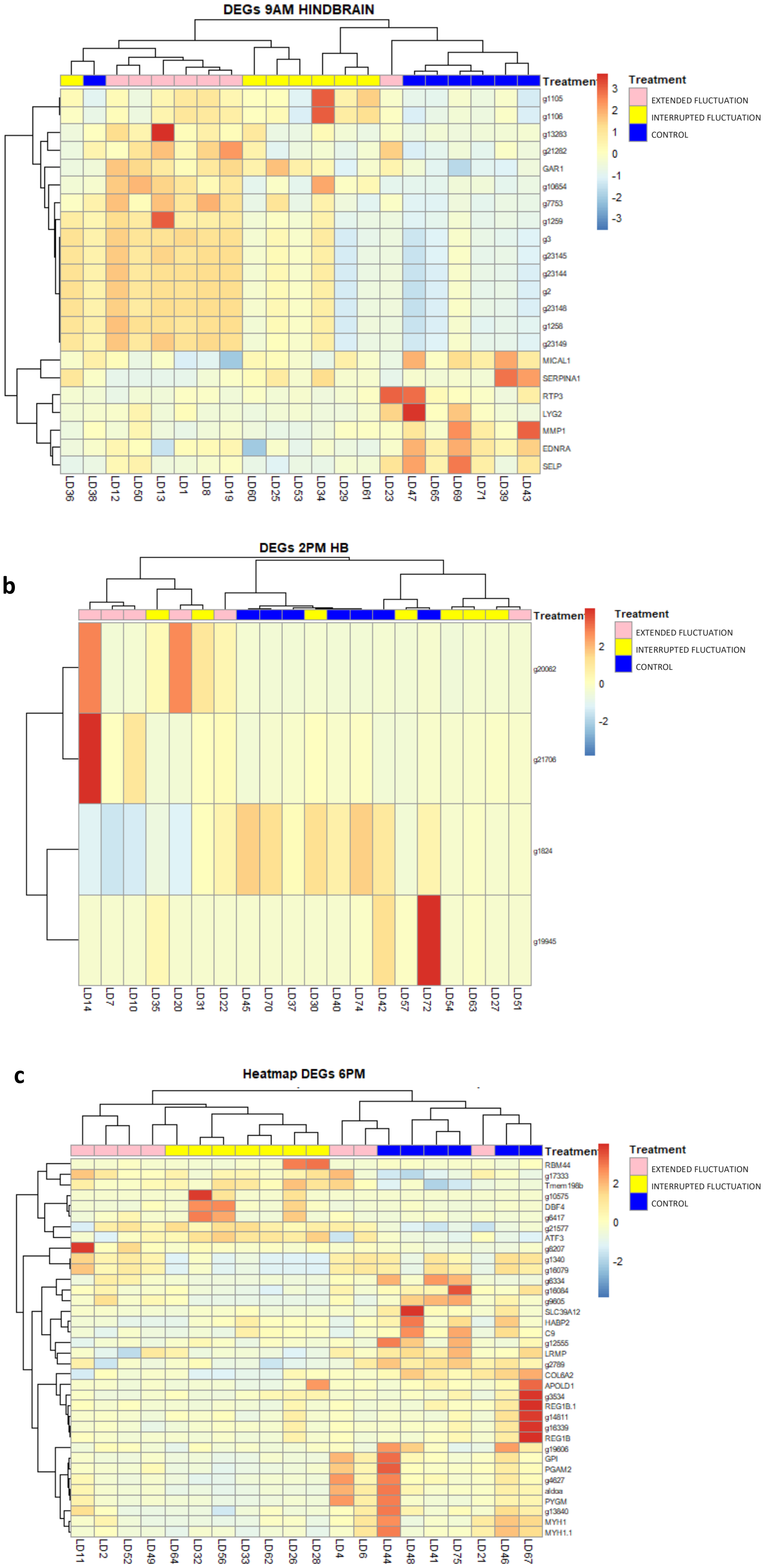

**Figure S6.** Heatmap of significantly differentially expressed genes (DEGs) in the hindbrain pre-exposure (a), peak exposure (b) and post-exposure (c).

### WGCNA ANALYSES

#### WGCNA FOREBRAIN

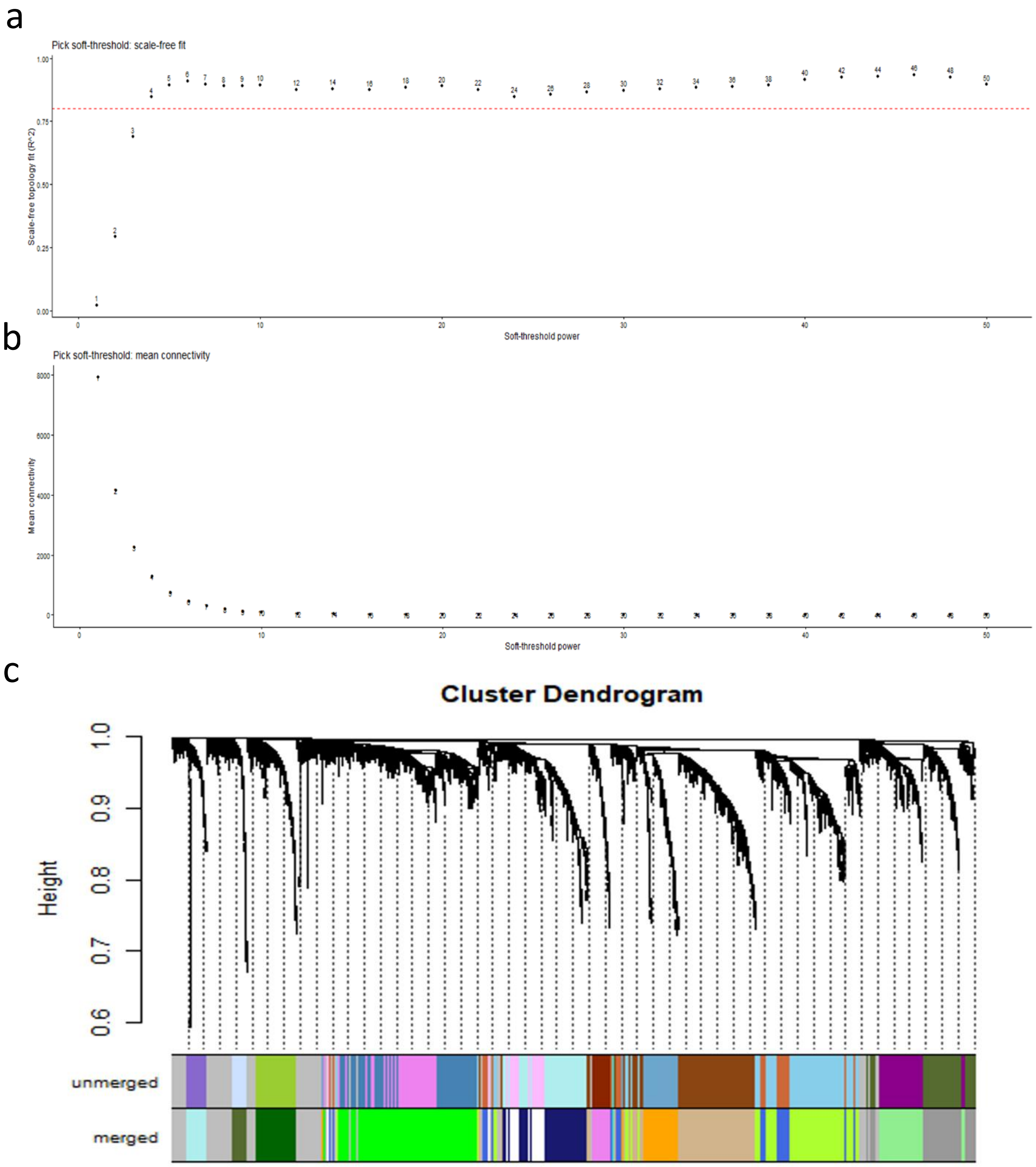

**Figure S7.** Scale-free topology model fit for the forebrain (a), mean connectivity plot for the forebrain (b) and WGCNA cluster dendrogram for forebrain (c). The branches of the dendrogram indicate clusters of highly connected genes. Panels a and b show the influence of the soft-thresholding power on the scale-free topology model fit ($R^2$) and mean connectivity, respectively.

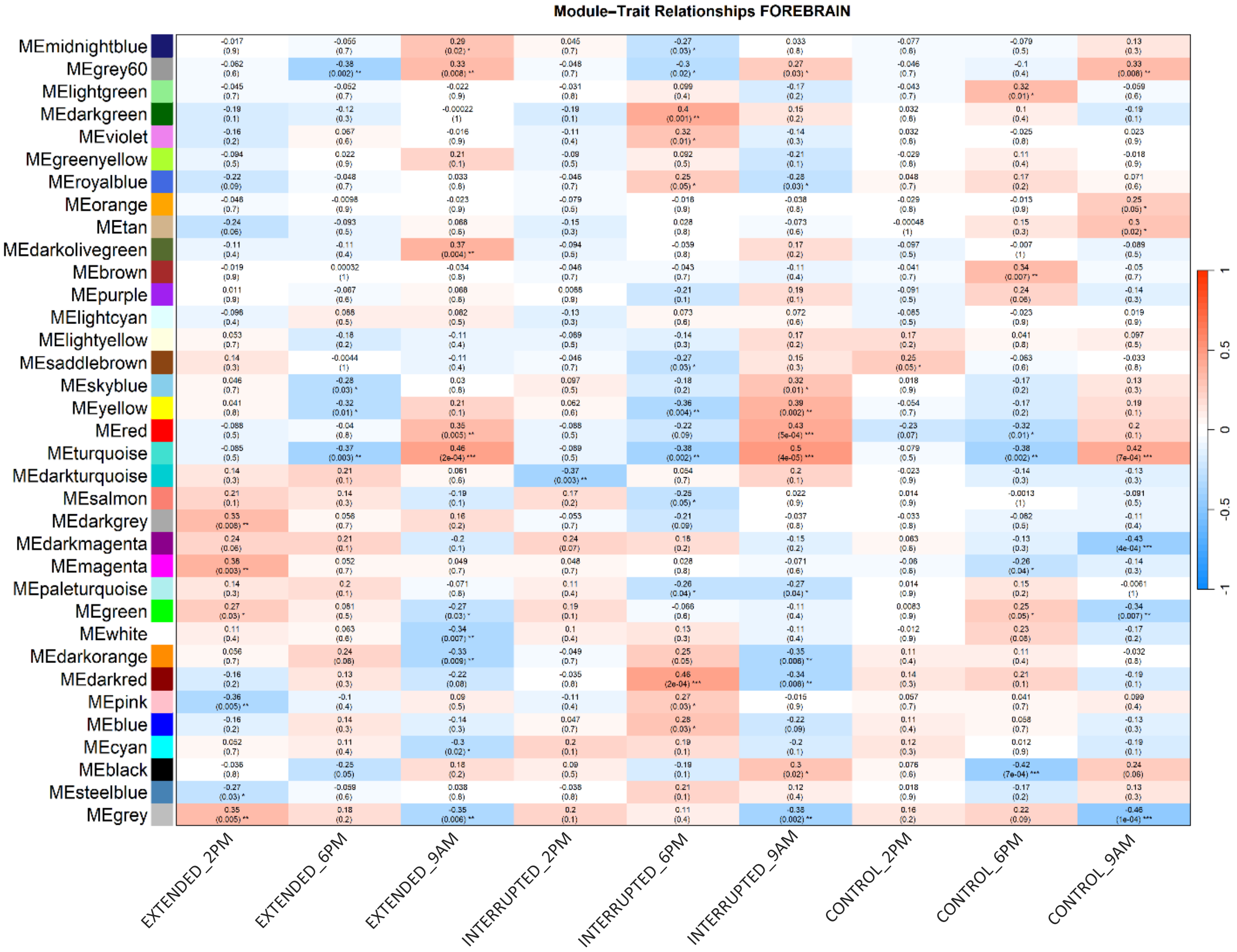



**Figure S8.** Module-trait relationship heatmap for different treatments at each time point obtained with weighted gene co-expression analysis (WGCNA). The value in the box indicates the module's correlation with the trait, followed by the p-value in brackets. The boxes are colored based on the module's correlation with the trait: red indicates a strong positive correlation, while blue indicates a strong negative correlation.

### WGCNA HINDBRAIN

a

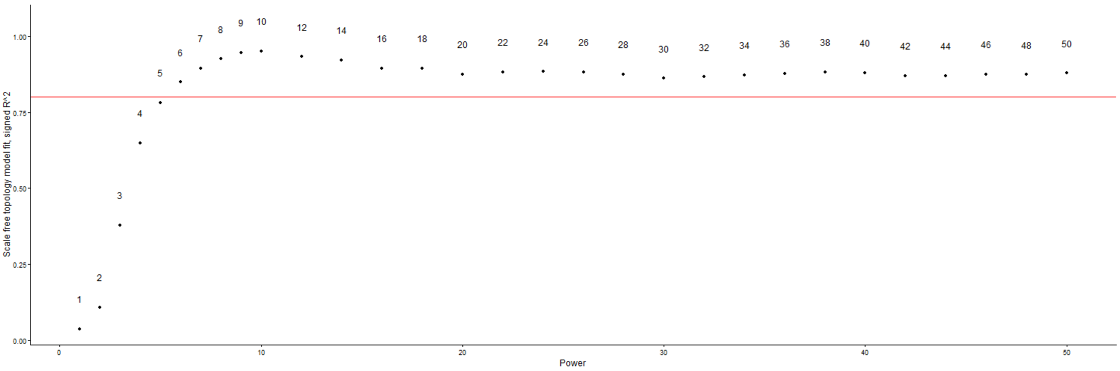



b

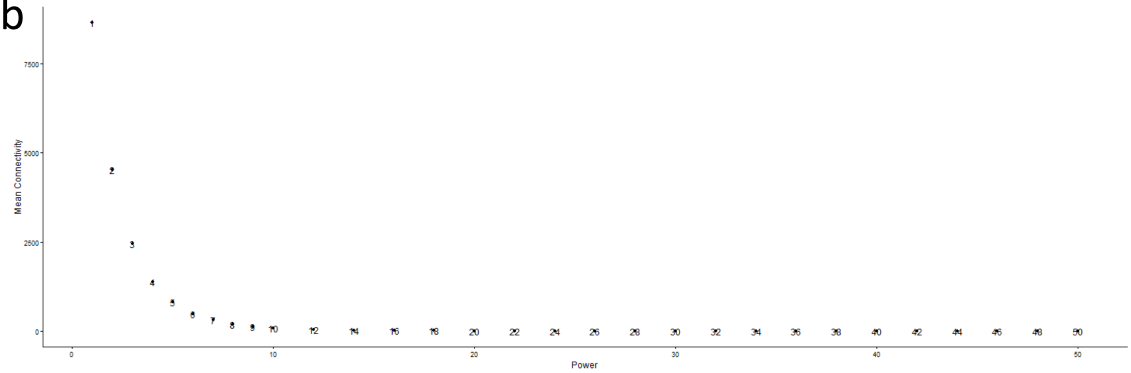



c

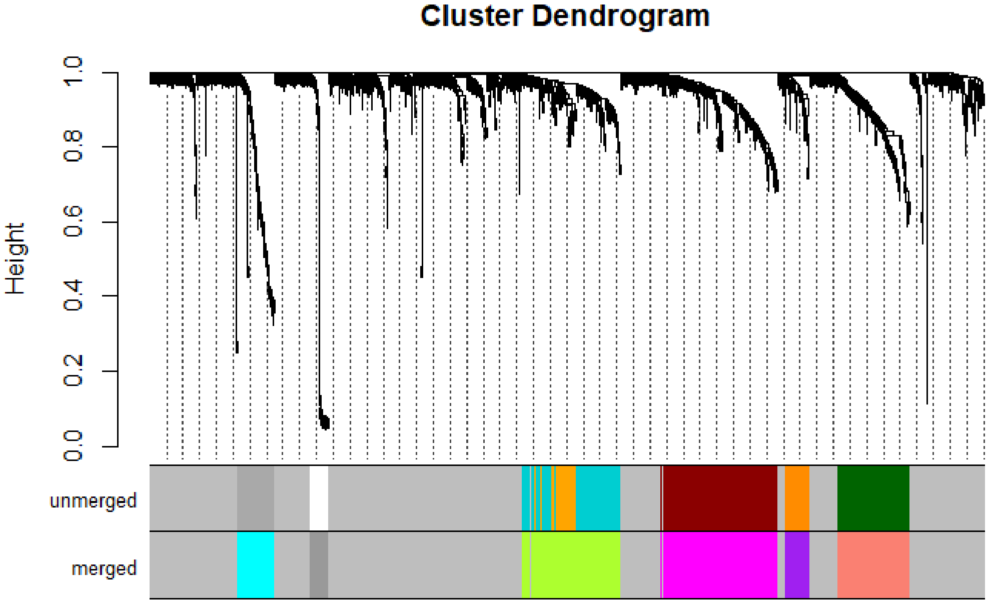

**Figure S9.** Scale-free topology model fit for the hindbrain (a), mean connectivity plot for the hindbrain (b) and WGCNA cluster dendrogram for the hindbrain(c). The branches of the dendrogram indicate clusters of highly connected genes. Panels a and b show the influence of the soft-thresholding power on the scale-free topology model fit ($R^2$) and mean connectivity, respectively.

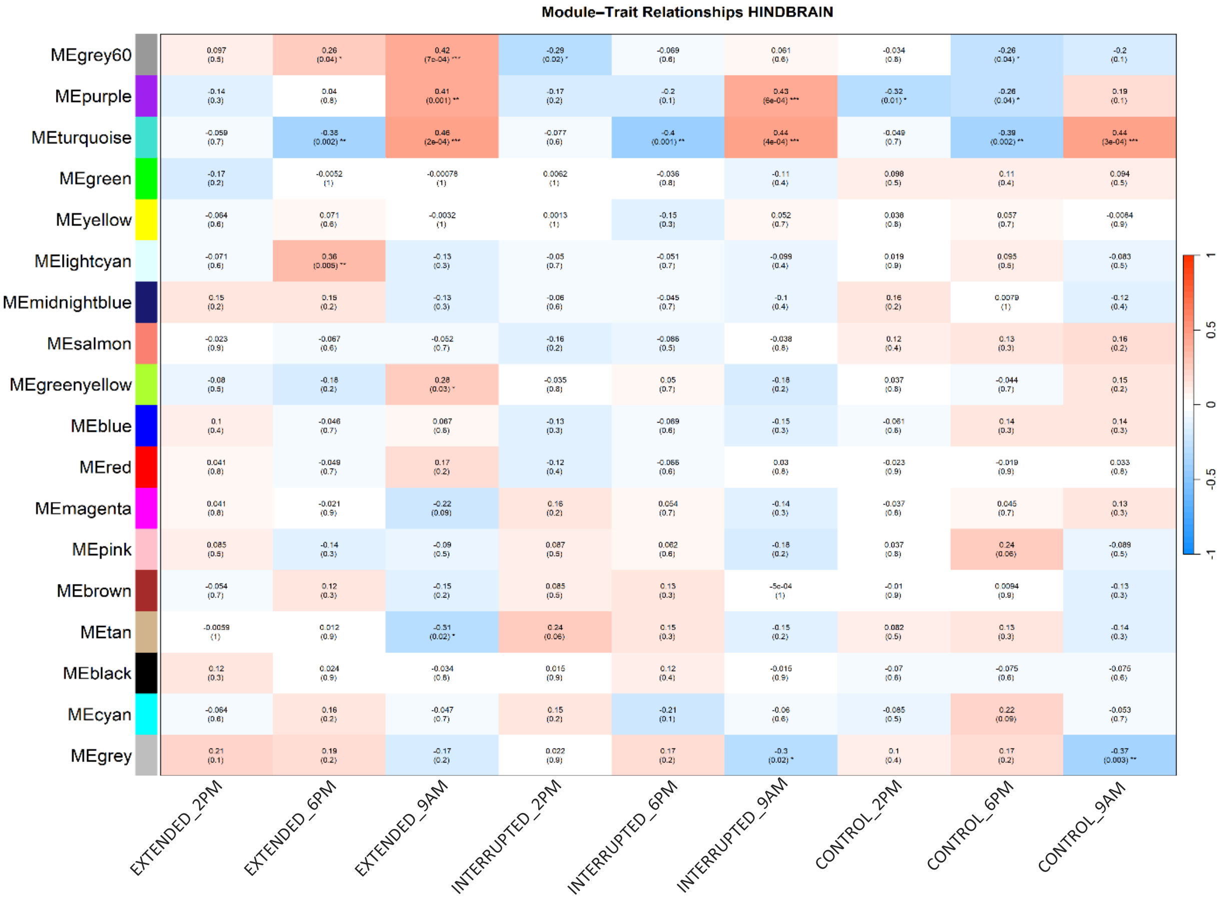


**Figure S10.** Module-trait relationship heatmap for different treatments at each time point obtained with weighted gene co-expression analysis (WGCNA). The value in the box indicates the module's correlation with the trait, followed by the p-value in brackets. The boxes are colored based on the module's correlation with the trait: red indicates a strong positive correlation, while blue indicates a strong negative correlation.
